# Strain-specific detection of *Lactiplantibacillus plantarum* by peripheral gustatory receptor neurons stimulates plasmatocyte differentiation in *Drosophila* larvae

**DOI:** 10.64898/2026.12.08.772272

**Authors:** Léo Sillon, Saulius Kulakauskas, Pascal Courtin, Christine Péchoux, Anne Aucouturier, Luis G. Bermúdez-Humarán, Loïc Briand, Eugénie Huillet, Pierre-Yves Musso

**Author notes:** These authors contributed equally to this work (Eugénie Huillet, Pierre-Yves Musso).

## Abstract

Environmental bacteria can shape host physiology through direct detection, without infection or colonization. Recently, we showed that peripheral gustatory receptor neurons (pGRNs) detect the Gram-negative bacteria *Escherichia coli*. This detection triggers macrophage-like plasmatocyte differentiation in *Drosophila* larvae. However, whether pGRNs respond similarly to all bacterial species remains unknown. Here, we tested two strains of the environmental Gram-positive *Lactiplantibacillus plantarum* bacteria. We show that gustatory detection of one specific *L. plantarum* strain promotes plasmatocyte differentiation. This reveals that the ability of environmental bacteria to stimulate cellular immunity is strain specific. In contrast, purified amidated DAP-type peptidoglycans (PGN) from both strains stimulated plasmatocyte differentiation. Our findings provide the first direct evidence that PGN itself triggers plasmatocyte differentiation through gustatory detection. The strain-specific effect of live bacteria therefore likely involves additional bacterial components. Using *Gr66a-GAL4-driven RNAi*, we further show that Imd and JNK signaling pathways in these gustatory neurons are required for PGN-induced plasmatocyte differentiation. Together, our results reveal a neuro-immune axis through which gustatory detection of environmental bacteria and their PGN promotes plasmatocyte differentiation in *Drosophila* larvae.

## INTRODUCTION

The sensory system enables organisms to detect and interpret changes in their internal and external environments. It senses physical and chemical cues and relays this information to the nervous system, allowing animals to adapt their behavior and physiology to changing conditions^1^. Sensory perception, such as olfaction and gustation, is therefore essential for locating nutrients, avoiding harmful stimuli such as pathogens, maintaining physiological balance, and interacting with other organisms^2^. Beyond controlling food choice, gustatory perception also affects metabolism and other physiological processes, such as water homeostasis and lifespan regulation^3,4^. Peripheral gustatory receptor neurons (pGRNs), located in gustatory organs exposed to the external environment, sample material before it reaches the gut^5,6^.

*Drosophila* continuously ingests bacteria present in its food, such as decaying fruit. pGRNs are therefore directly exposed to bacterial cues during feeding^7^. For example, adult flies detect bacterial products such as lipopolysaccharide, a major component of the outer membrane of Gram-negative bacteria, through gustatory pathways^8,9^. pGRNs also detect peptidoglycans (PGN), a major component of the bacterial cell envelope, and this detection triggers non-canonical NF-κB-dependent responses^10^. These findings indicate that pGRNs provide a sensory route through which the nervous system detects environmental microorganisms. Sensory neurons participate in immune regulation. They maintain hematopoietic progenitors and support cellular defenses against parasitoid wasps^11,12^. In addition to these internal cues, a previous study demonstrated that Gr66a pGRN detect bacteria through PGN recognition, stimulating plasmatocyte differentiation in the larval lymphatic glands (LGs)^13^. This finding links the detection of bacteria by pGRNs to the regulation of hematopoiesis. The LG is a particularly suitable model for studying this neuroimmune interaction. It is the primary site of hematopoiesis in *Drosophila*^14^. It produces several hemocyte types, including plasmatocytes, the main circulating immune cells responsible for phagocytosis and pathogen clearance^15^. The LGs shows strong plasticity, responding to pathogenic challenge, nutrient status, hormonal signals, and oxidative stress^12,16,17^. For example, nutritional signals such as essential amino acids are be sensed directly by hematopoietic progenitors, whereas oxidative and endocrine signals regulate the activity of the hematopoietic niche^12,16,18^.

In *D. melanogaster*, PGN, a major component of the bacterial cell envelope, is recognized by pattern recognition receptors (PRRs). These include peptidoglycan recognition proteins (PGRPs) and Gram-negative bacteria-binding protein 1^19^. PGN exhibit substantial structural diversity. Distinct chemotypes defined by variations in composition, cross-linking patterns, and chemical modifications^20^. These structural differences shape immune recognition and shape downstream signaling responses. In particular, the Lys-type PGN is commonly found in Gram-positive bacteria preferentially activates the Toll pathway. In contrast, DAP-type PGN, found mostly in Gram-negative bacteria and some Gram-positive species, activates the Imd and JNK pathways^21,22^. Furthermore, DAP-type PGN modifications such as amidation observed in *Lactiplantibacillus plantarum,* can alter its immunostimulatory properties and affect downstream immune pathway activation, adding another layer of complexity^23,24^. In *D. melanogaster*, PGN recognition is classically described in the context of infection^21^. Released PGN from bacteria is detected by immune cells such as hemocytes, and immune tissues such as the fat body and the gut epithelium^25^. This recognition triggers antimicrobial peptide synthesis and can also stimulate plasmatocyte activity^26^. We recently demonstrated that, prior to ingestion, Gr66a pGRN detect *Escherichia coli* through PGRP-LC. This detection increases the proportion of plasmatocytes in LGs^13^. However, two questions remained open. Does this gustatory immune response extend to other bacterial species? And is PGN itself the cue that triggers this response?

*L. plantarum* is a versatile lactic acid bacterium. It is found in fermented plants, dairy, and meat products, as well as in the gastrointestinal tract of hosts ranging from insects to humans, reflecting its broad metabolic adaptability^27^. In *D. melanogaster*, *L. plantarum* is a dominant member of the natural gut microbiota, alongside *Acetobacter* species^28,29^. Its PGN contains amidated DAP residues and can activate Imd signaling through PGRP-mediated recognition^30,31^. However, whether pGRNs detect this bacterium or its type of PGN to produce immune effects has not been examined. To address these questions, we exposed *Drosophila* larvae to two closely related *L. plantarum* strains, either as live bacteria or as purified PGN, and examined their immune response^32,33^.

Here, we show that only one *L. plantarum* strain promotes plasmatocyte differentiation. In contrast, highly purified amidated DAP-type PGN from both strains is sufficient to elicit this response through Gr66a pGRN detection. Our findings provide the first evidence that PGN itself is the bacterial cue that triggers this gustatory immune response. Furthermore, analysis of cell envelope mutants indicates that envelope thickness alone cannot explain the strain-specific difference. Other envelope features or bacterial metabolites may contribute to this response. Finally, we identify key components of the molecular pathway linking PGN detection to plasmatocyte differentiation, revealing the involvement of Imd and JNK signaling in Gr66a neurons.

## RESULTS

### A single *L. plantarum* strain stimulates larval plasmatocyte differentiation

Exposure to *E. coli* stimulates plasmatocyte differentiation in *Drosophila* larvae^13^. We therefore asked whether gustatory exposure to other environmental bacterial species could elicit a similar response. To address this, we monitored the proportion of plasmatocytes in third-instar larval LGs after a short exposure to two environmental *L. plantarum* strains, namely *Lp1* and *Lp2* (see Table 1)^32,33^. By staining plasmatocytes with the anti-P1 antibody, we found that exposure to *Lp2*, but not *Lp1*, significantly increased the proportion of P1-positive cells compared with unexposed controls (60%) (Fig. 1A-B, S2A-C). This increase reflects enhanced plasmatocyte differentiation within LGs. Both selected strains showed similar growth kinetics. Differences in our larval assays therefore reflected biological properties rather than differences in bacterial density at the time of testing (Fig. S1). Thus, the capacity of *L. plantarum* to stimulate plasmatocyte differentiation is strain dependent.

**Fig. 1.**
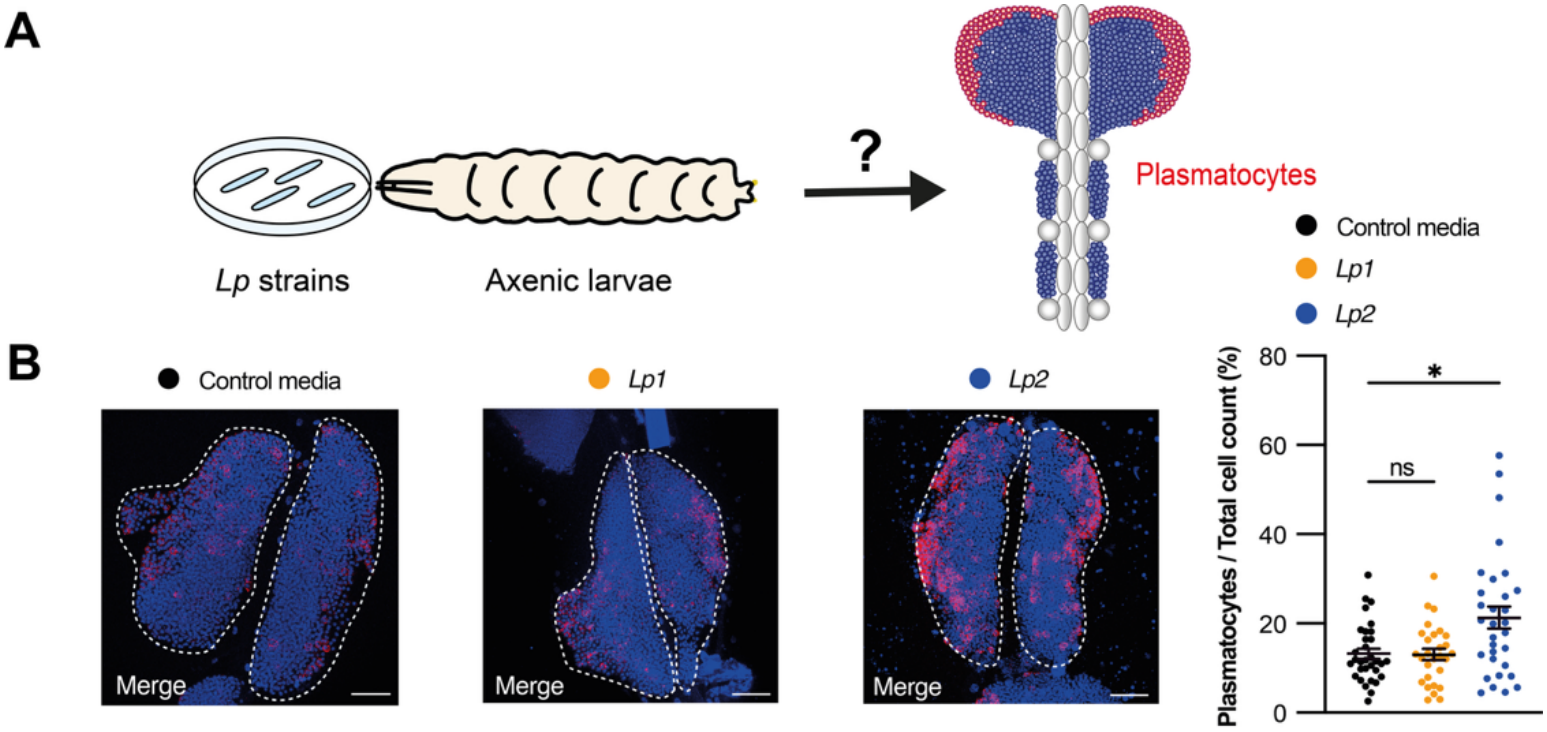
Tasting some *L. plantarum* strains promotes strain-specific plasmatocyte differentiation. (**A**) Schematic representation of the protocol for the exposure of axenic larvae with *Lp1* and *Lp2* strains. Axenic larvae are transferred to MRS plates containing either *Lp* strains (or without as a control) before LGs dissections. (**B**) Staining of LGs nuclei (DAPI-blue) and plasmatocytes (P1-red) of larvae exposed to control medium (*n* = 35), *Lp1* strain (*n* = 28) and *Lp2* strain (*n* = 31), and quantification of the ratio between plasmatocytes and total nuclei (right). Confocal microscope imaging scale bars are 50 µm. Values are shown as a scatterplot with main traits representing the mean ± SEM. Statistical tests: one-way ANOVA with Dunnet post hoc; \**p* < 0.05; ns: non significant.

**Table 1.** Isolation of *Lp2* spontaneous mutants by sedimentation on semi-liquid medium.

| **Strains**<br>***L. plantarum*** | **Relevant features** | **Origin** |
|---|---|---|
| ***Lp1***<br>**LBH1062<sup>32</sup>** | Wild-type strain<br>Strong lysosyme resistance<br>Strong acid tolerance | Isolated from fermented agave beverage (traditional pulque production) |
| ***Lp2***<br>**LM02<sup>33</sup>** | Wild-type strain<br>Strong lysosyme resistance<br>Low acid tolerance | Isolated from fermented agave beverage (mezcal production) |
| ***Lp2X*** | Spontaneous mutant<br>Derivative of ***Lp2*** | This work |
| ***Lp2Y*** | Spontaneous mutant<br>Derivative of ***Lp2*** | This work |
| ***Lp2Z*** | Spontaneous mutant<br>Derivative of ***Lp2*** | This work |

### Amidated DAP-type PGN is sufficient to stimulate plasmatocyte differentiation

A previous study proposed that DAP-containing PGN extracted from an *E. coli* laboratory strain could be the bacterial cue stimulating plasmatocyte differentiation through gustatory detection^13^. We therefore asked the difference between live *Lp1* and *Lp2* strains was caused by their PGN. We prepared highly purified PGN from *Lp1* (non-inducing) and *Lp2* (inducing) (Fig. S3). As expected, RP-HPLC analysis of PGN showed that both *L. plantarum* strains produce PGN with amidated DAP residues, consistent with previous reports (Fig. S3)^31^. Notably, PGN preparations from both strains induced a significant 70% increase in the proportion of plasmatocytes (Fig. 2A–B and S4A–C). The lack of response observed with live *Lp1* bacteria (Fig. 1A-B and S2A-C) is therefore unlikely to result from an inability of its PGN to promote plasmatocyte differentiation. Because PGN is embedded within the bacterial cell envelope, where surrounding polymers and cell-surface proteins can mask it. Its accessibility may thus differ between *Lp1* and *Lp2*^34^. We therefore hypothesized that differences in cell envelope organization may account for the distinct ability of these strains to induce plasmatocyte differentiation.

**Fig. 2.**
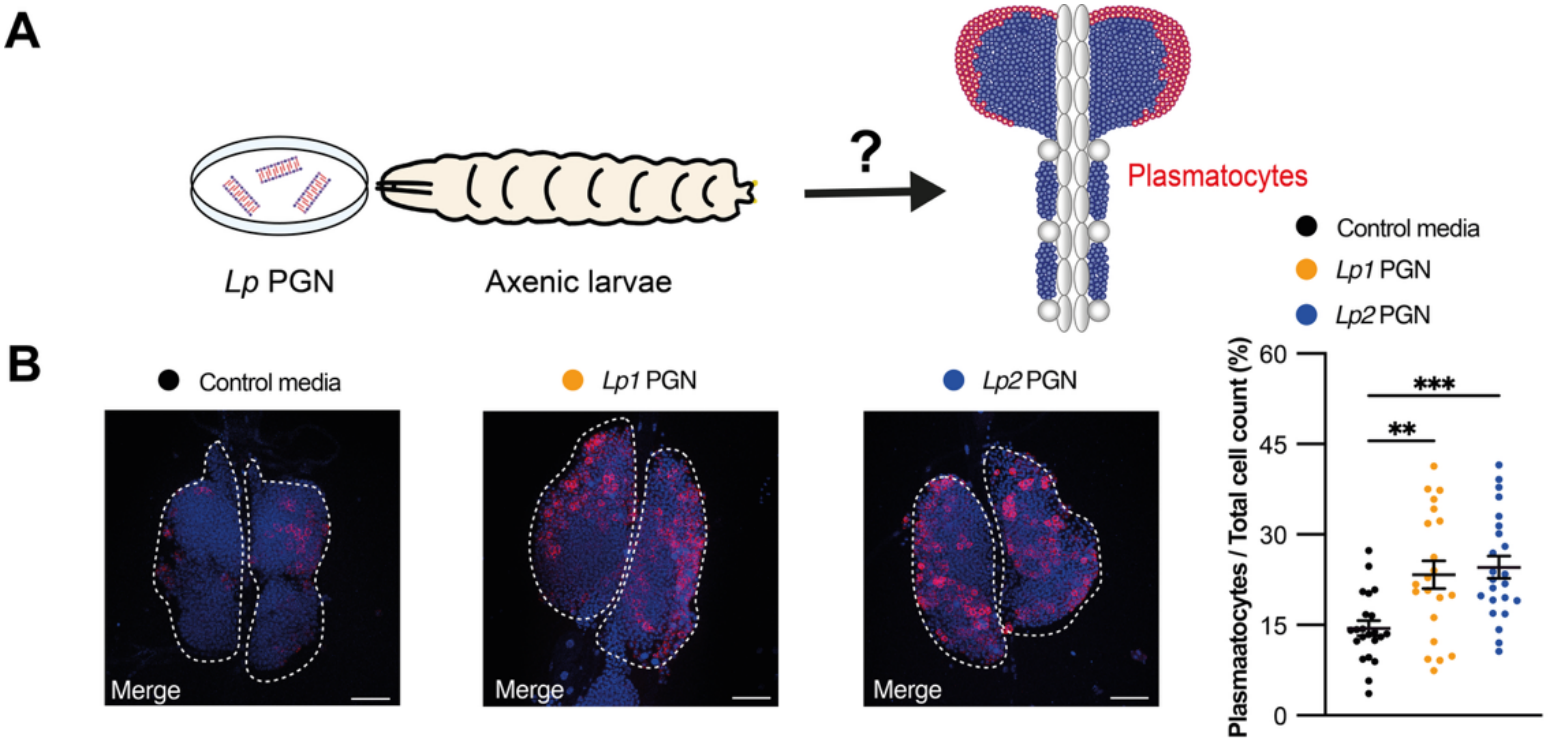
Tasting *L. plantarum* peptidoglycan promotes plasmatocyte differentiation. (**A**) Schematic representation of the protocol for the exposure of axenic larvae with *Lp1* and *Lp2* PGN. Axenic larvae are transferred to agar plates containing either *Lp* PGN (100 µg/mL) or without (control) before LGs dissections. (**B**) Staining of LGs nuclei (DAPI-blue) and plasmatocytes (P1-red) of larvae exposed to a control medium (*n* = 25), *Lp1* PGN (*n* = 23), *Lp2* PGN (*n* = 23), and quantification of the ratio between plasmatocytes and total nuclei (right). Confocal microscope imaging scale bars are 50 µm. Values are shown as a scatterplot with main traits representing the mean ± SEM. Statistical tests: one-way ANOVA with Dunnet post hoc; \*\**p* < 0.01; \*\*\**p* < 0.001.

### Cell envelope thickness does not determine plasmatocyte differentiation

We first tested whether differences in bacterial cell envelope thickness could influence PGN accessibility. *Lp1* had a significantly thinner cell envelope (20%) than *Lp2* (Fig. 3A). We therefore generated *L. plantarum* mutants with altered cell envelope thickness. *Lp2X* had a significantly thicker cell envelope than *Lp2*. In contrast, the *Lp2Y* and *Lp2Z* mutants had cell envelope thicknesses similar to that of the naturally thinner, non-inducing *Lp1* strain (Fig. 3A). This strain collection allowed us to test whether differences in cell envelope thickness accounts for the observed variation in hematopoietic responses. We next exposed larvae to these *L. plantarum* mutants and quantified their effect on the proportion of differentiated plasmatocytes. *Lp2X* reproduced the response induced by *Lp2* (Fig. 3B-C and S5A-C). However, *Lp2Y* and *Lp2Z* mutants also stimulated plasmatocyte differentiation to a level comparable to *Lp2*, despite having a cell envelope thickness similar to that of the non-stimulatory *Lp1* strain. Cell envelope thickness alone therefore cannot account for the difference in plasmatocyte differentiation. Other bacterial features may modulate PGN-induced plasmatocyte differentiation.

**Fig. 3.**
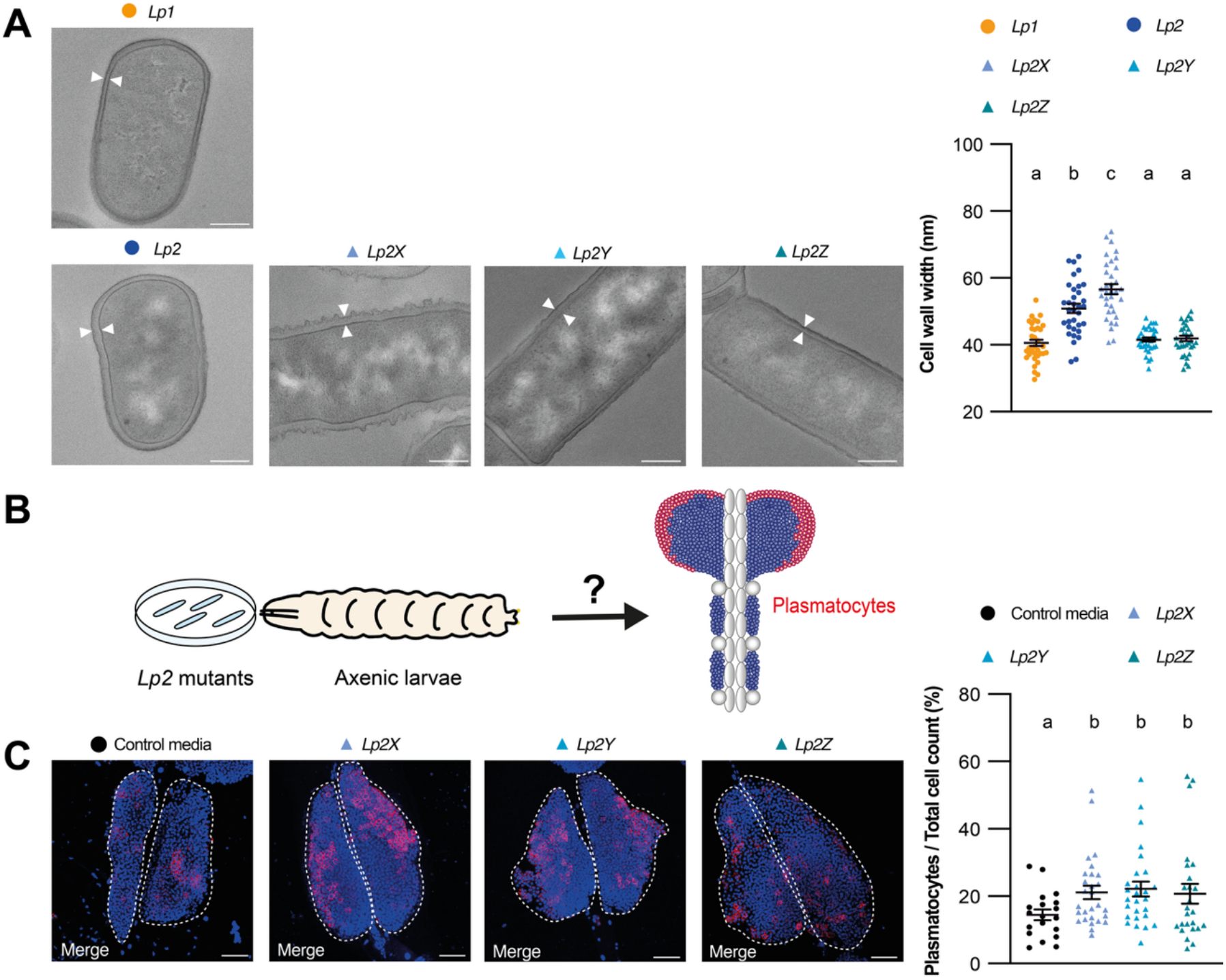
Cell wall thickness does not determine strain-specific plasmatocyte differentiation. (**A**) Transmission electron microscopy images of *Lp1* (*n* = 34), *Lp2* (*n* = 34), *Lp2X* (*n* = 34), *Lp2Y* (*n* = 34), and *Lp2Z* (*n* = 34) and measurement of cell wall thickness (white arrows). Scale bars are 250 nm. (**B**) Schematic representation of the protocol for the exposure of axenic larvae with *Lp2* mutants. Axenic larvae are transferred to agar plates supplemented with either *Lp2* or *Lp2* mutant strains, or to plates without bacteria (control), prior to LGs dissection. (**C**) Representative images of LGs stained for nuclei (DAPI, blue) and plasmatocytes (P1, red) in axenic larvae (*n* = 20) or larvae exposed to *Lp2X* (*n* = 28), *Lp2Y* (*n* = 27), or *Lp2Z* (*n* = 25), and quantification of the ratio of plasmatocytes to total nuclei. Confocal microscope imaging scale bars are 50 µm. Values are shown as a scatterplot with main traits representing the mean ± SEM. Statistics: (B) one-way ANOVA with Tukey’s post hoc test for multiple comparisons; (C) one-way ANOVA with Dunnett’s post hoc test, comparing each mutant to the axenic control. Different letters indicate statistically significant differences between groups (p < 0,05).

Having shown that gustatory PGN exposure promotes plasmatocyte differentiation, we next sought to (*i)* confirm that pGRNs are required, and (*ii*) identify the molecular pathway within pGRNs that mediates this taste-induced modulation of immunity.

### A gustatory neuro-immune pathway links the detection of bacterial PGN by pGRNs to plasmatocyte regulation

To identify the molecular mechanisms underlying amidated PGN-induced modulation of plasmatocyte differentiation, we first focused on the pGRNs previously shown to mediate bacterial detection. We had previously demonstrated that Gr66a gustatory neurons, located in peripheral gustatory organs rather than in the gut, participate in the regulation of cellular immunity in response to *E. coli* through the Imd pathway^13,35^. However, whether amidated DAP-type PGN engages the same immune signaling pathway in gustatory neurons remained unknown. Because PGN amidation can influence immune recognition^24^, we hypothesized that additional immune pathways might contribute to the hematopoietic response to *L. plantarum* PGN. In addition to Imd, the Toll and JNK pathways have established roles in the immune response to bacterial infection in *Drosophila*^21,36^. We therefore investigated whether these pathways are also involved within Gr66a pGRN to translate amidated DAP-type PGN detection into hematopoietic modulation, by specifically knocking down key genes of each pathway using the *Gr66a-GAL4* driver. We targeted *Dredd*, a central component of the Imd pathway; *Cactus*, a regulator of the Toll pathway; and *Basket*, the *Drosophila* JNK orthologue (Fig. 4A and S6A)^25^. Under basal conditions, in the absence of PGN exposure, *Dredd* knockdown in Gr66a gustatory neurons did not affect the proportion of plasmatocytes compared with control larvae (Fig. 4B-C and S6B, C, F and G). In contrast, knockdown of either *Cactus* or *Basket* significantly reduced the basal proportion of plasmatocytes by 30% (Fig. 4B, E and S6B, E, F and I). We then examined the response to PGN exposure (Fig. 4B-D and S6D and H). In control larvae, PGN exposure significantly increased the proportion of plasmatocytes compared with axenic conditions. In contrast, *Dredd* knockdown completely abolished this response (Fig. 4B, C, E and S6D and H). *Basket* knockdown gave a similar result. *Basket* RNAi larvae displayed a lower basal plasmatocytes ratio. Yet PGN exposure failed to further increase this ratio compared with sterile conditions. JNK signaling is therefore also required for this immune response. In contrast, *Cactus* knockdown did not prevent the response to PGN (Fig. 4B, C, E and S6D and H).

**Fig. 4.**
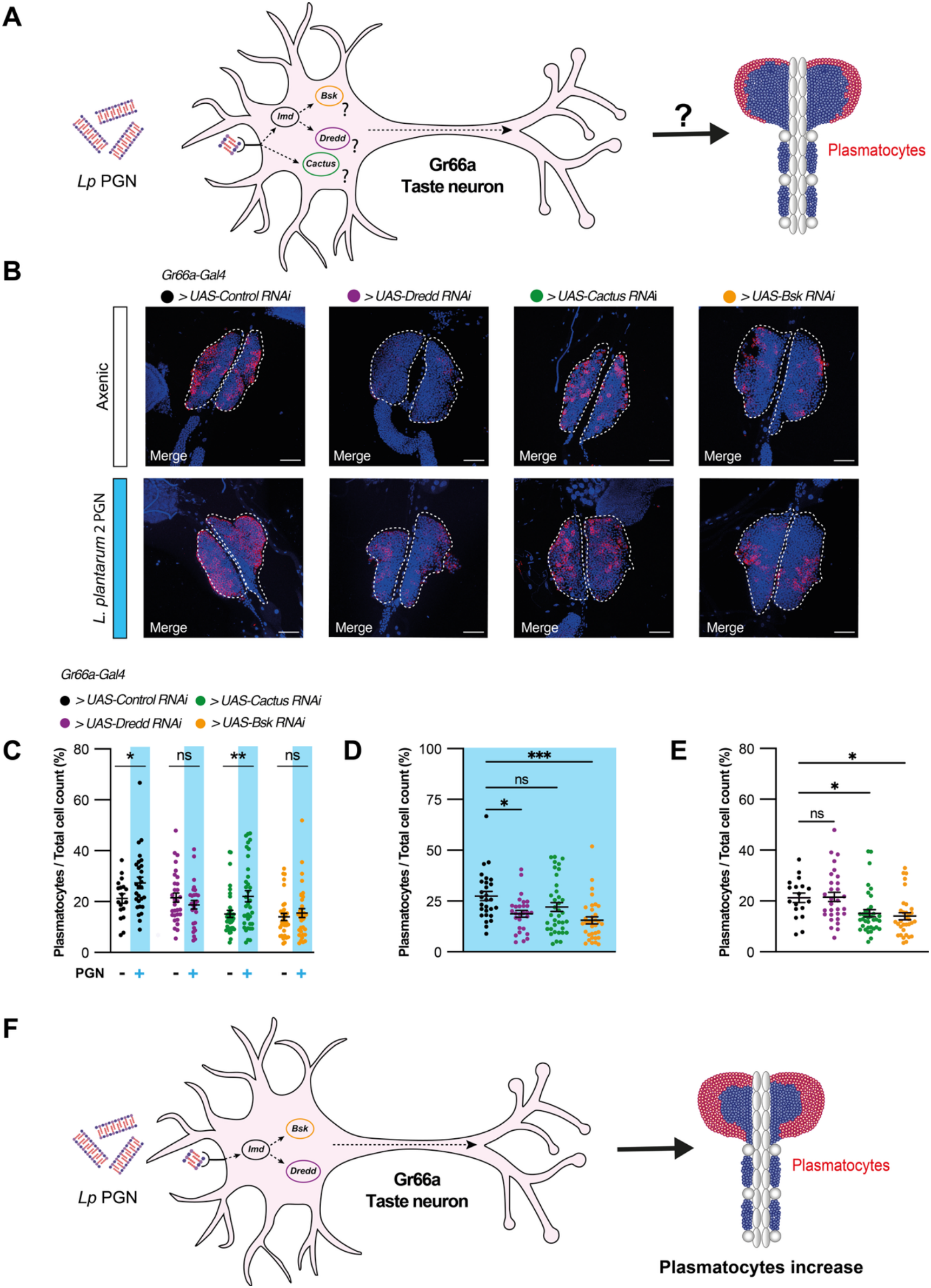
A gustatory neuro-immune pathway links bacterial peptidoglycan chemodetection to hematopoietic regulation. (**A**) Schematic of the experimental protocol: axenic larvae expressing an empty RNAi control, *dredd* RNAi (Imd pathway), *cactus* RNAi (Toll pathway), or *basket* RNAi (JNK pathway) under the control of *Gr66a-GAL4* were exposed to either sterile medium or medium supplemented with purified *Lp2* PGN before LG dissections. (**B**) Representative images of LGs stained for nuclei (DAPI, blue) and plasmatocytes (P1, red) in larvae exposed to control medium (*Gr66a-GAL4>UAS-control RNAi*, *n* = 18; *Gr66a-GAL4>UAS-dredd RNAi*, *n* = 30; *Gr66a-GAL4>UAS-cactus RNAi*, *n* = 37; *Gr66a-GAL4>UAS-basket RNAi*, *n* = 33) or PGN from *Lp2* (*Gr66a-GAL4>UAS-control RNAi*, *n* = 28; *Gr66a-GAL4>UAS-dredd RNAi*, *n* = 28; *Gr66a-GAL4>UAS-cactus RNAi*, *n* = 37; *Gr66a-GAL4>UAS-basket RNAi*, *n* = 34). Confocal microscope imaging scale bars are 50 µm. (**C**) Quantification of the ratio of plasmatocytes to total nuclei for each genotype in response to control medium or PGN exposure, illustrating the effect of PGN within each genetic background. (**D)** Same quantification restricted to PGN-exposed larvae, comparing each RNAi genotype to the control RNAi, highlighting the requirement for Dredd and Basket in the PGN-induced response. (**E**) Same quantification restricted to control-medium larvae, comparing each RNAi genotype to the control RNAi, showing the contribution of Cactus and Basket to basal plasmatocyte differentiation. (**F**) Proposed pathway signaling model: gustatory detection of *Lp* PGN by Gr66a taste neurons promotes plasmatocyte differentiation through the Imd and JNK signaling pathways. Values are shown as a scatterplot with main traits representing the mean ± SEM. Statistics: (C) two-tailed unpaired *t*-test comparing control medium versus PGN exposure within each genotype; (D, E) one-way ANOVA with Dunnett’s post hoc test, comparing each RNAi genotype to the control RNAi within the same condition; \**p* < 0.05; \*\**p* < 0.01; \*\*\**p* < 0.001; ns: non-significant.

Knockdown of *Dredd* or *Basket* in *Gr66a* neurons prevented the amidated PGN-induced increase in plasmatocyte differentiation (Fig. 4F). pGRNs therefore relay PGN detection to the immune system through Dredd- and Basket-dependent signaling. In addition, the reduced basal plasmatocyte ratio observed in *Basket* and *Cactus* knockdown genotypes suggests that these pathways help maintain the basal hematopoietic state.

## DISCUSSION

Our findings show that *L. plantarum* strains differ in their ability to promote larval plasmatocyte differentiation, whereas their purified amidated DAP-type PGN induces a strain-independent response. This discrepancy suggests that, beyond the intrinsic activity of PGN, other bacterial cell envelope features or secreted factors may influence PGN detection by pGRNs. To our knowledge, this study provides the first evidence that the gustatory detection of DAP-type PGN can directly modulate the immune system by regulating plasmatocyte differentiation. We also identify Imd and JNK signaling in Gr66a neurons as key components of this response. Together, our results reveal a gustatory neuro-immune pathway linking bacterial cell envelope to plasmatocyte differentiation in *Drosophila* larvae.

### Strain-specific stimulation of plasmatocyte differentiation

Our results show that live *L. plantarum* can affect larval plasmatocyte differentiation under the non-invasive exposure conditions used in this study. This finding extends the known plasticity of *Drosophila* hematopoiesis by identifying gustatory perception of microorganisms as a new sensory input influencing hemocyte populations and function^14,37^. It is also consistent with recent evidence showing that *Drosophila* larvae use gustatory receptor neurons to detect *E. coli* and stimulate cellular immunity^13^. Importantly, the tested *Lp* strains did not induce identical responses despite belonging to the same species. Species identity alone may therefore not be sufficient to predict how a bacterial strain will affect host physiology. Instead, differences between closely related strains may influence how microbial molecules are presented to the host. This interpretation is consistent with previous studies showing that *L. plantarum* strains can modulate *Drosophila* larval growth through distinct bacterial and host mechanisms^38,39^. Different strains may induce distinct developmental outcomes, potentially reflecting differences in cell envelope composition and/or the production of secreted metabolites. Our results therefore extend the role of environmental bacteria beyond nutritional or colonization-related effects. Even brief exposure to bacteria can also modulate the hematopoietic state through pGRN-mediated detection.

### PGN accessibility, but not taste-induced immunostimulatory property, promotes plasmatocyte differentiation

Exposure of larvae to highly purified amidated DAP-type PGN from both *Lp1* and *Lp2* significantly increased the plasmatocyte ratio. PGN detection is therefore sufficient to promote plasmatocyte differentiation. To our knowledge, this is the first direct evidence that purified PGN can stimulate plasmatocyte differentiation through gustatory detection. In our previous study, this effect was inferred indirectly from exposure to intact bacteria combined with receptor knockdown^13^.

A central finding of our work is the dissociation between the response to live bacteria to purified PGN. Not all live strains increased the proportion of differentiated plasmatocytes. Yet PGN purified from both strains induced a comparable immune response. The lack of response to live *Lp1* is therefore unlikely to reflect an intrinsic inability of its PGN to trigger the immune pathway. Rather, *Lp1* PGN contains the relevant immunostimulatory signal once it is accessible to the host.

### Bacterial envelope thickness does not account for the strain-specific response

The cell envelope thickness analysis provides additional information about the structural basis of this response. Although *Lp1* had a thinner envelope than *Lp2* (20%). Yet cell envelope thickness alone did not predict the plasmatocyte response. Indeed, mutants with envelope thicknesses similar to either native strain still stimulated plasmatocyte differentiation. The genetic modifications in these mutants did not specifically target cell envelope thickness. They may also affect PGN, cell morphology, cell envelope composition, or other bacterial cues. These experiments therefore do not isolate cell envelope thickness as a key variable. However, they argue against a simple model in which a thinner envelope uniformly prevents PGN detection. Instead, they suggest that more subtle molecular features of PGN, together with secondary cell envelope properties, may govern its accessibility to immune receptors of pGRNs^36,40,41^. Similar principles have emerged in other *L. plantarum*-host interactions, where specific cell envelope modifications, such as teichoic acids or exopolysaccharides, influence biological activity in the fly^39,42^.

### Gr66a neurons relay PGN detection via Imd and JNK signaling

For the increase in plasmatocyte differentiation to occur, bacterial material must first reach the larval gustatory system. Larval taste organs, including the terminal organ, are exposed to the external environment and express multiple chemosensory receptors^43^. Our previous work indicates that Gr66a neurons mediate the effect on plasmatocyte differentiation. These neurons are found in peripheral gustatory organs, but not in the gut^13,43^. They may therefore provide an early surveillance system that detects bacterial material before substantial food processing or bacterial invasion occurs.

Because larvae were only exposed to bacteria under non-invasive conditions, the increase in plasmatocyte differentiation is unlikely to be the result of a conventional systemic infection response. It may instead correspond to a regulatory from of immunity, such as immune priming, tolerance, or the adjustment of hematopoietic activity to further microbial exposure. This is consistent with the broader view that microbial detection is coordinated with epithelial defenses, including antimicrobial peptide synthesis and reactive oxygen species production. Such coordination allows the host to respond to pathogens while limiting damage to beneficial or tolerated bacteria^44,45^.

Our previous work showed that PGRP-LC expression in Gr66a neurons is required for the priming of cellular immunity^13^. The PGN used here is amidated DAP-type PGN. We therefore hypothesized that its signal is detected through the same PGRP-LC/Imd pathway. The requirement for Dredd in Gr66a neurons supports this idea. DAP-type PGN is classically detected by PGRP receptors that activate Dredd-dependent NF-κB signaling^30,36^.

The additional requirement for *Basket*, the *Drosophila* JNK orthologue, indicates that the response is not mediated solely by the canonical NF-κB branch. JNK is a major downstream branch of Imd signaling. It can translate microbial detection into context-dependent cellular outputs^46,47^. Gustatory neurons may thus use an Imd-JNK pathway to convert PGN detection into a signal that regulates hematopoietic differentiation.

By contrast, *Cactus* knockdown did not prevent the amidated PGN-induced increase in differentiated plasmatocytes, although it reduced the basal plasmatocyte ratio. This suggests that Toll/NF-κB signaling contributes to basal hematopoietic homeostasis, whereas PGN-induced modulation through Gr66a neurons primarily depends on Imd and JNK signaling. Different NF-κB-associated pathways may therefore support distinct functions: basal hematopoietic maintenance, sensory immune priming, and overt infection responses.

### A gustatory neuro-immune axis for anticipatory immune regulation

Together, our results support a model in which larval plasmatocyte differentiation is tuned by microbial detection through a gustatory neuro-immune axis. The physiological outcome depends not only on the presence of PGN, but also on whether PGN is presented in a form that can be detected. More broadly, this response extends beyond *E. coli* to *L. plantarum*, a Gram-positive species whose DAP-type PGN chemically resembles that of Gram-negative bacteria, although it is amidated. Moreover, the observation that closely related *L. plantarum* strains produce different outcomes despite sharing a similar PGN chemotype. This model provides a possible mechanism by which larvae integrate information from environmental microbes before infection. Rather than replacing classical immune surveillance, pGRN detection may complement it by providing an initial sensory assessment of the microbial environment.

## MATERIALS AND METHODS

### Bacterial strains and culture conditions

Bacterial strains used in this study are listed in Table 1. *L. plantarum* wild-type strains and spontaneous mutant derivatives of *L. plantarum* 2 strains were grown in Man, Rogosa, and Sharpe (MRS) medium (BD Difco) at 37 °C.

Mutants with slow or fast sedimentation rates compared with *Lp2* sedimentation rate in a semi-liquid medium were obtained according to previously established protocol^48^ (Fig. S1).

### Transmission electron microscopy of *Lp* wild-type and mutant strains

Bacteria were fixed according to a previously established protocol^48^, then dehydrated and embedded in Epon resin (Delta Microscopies, France) according to previously established protocols^49^. Ultrathin sections (70 nm) were mounted onto 200-mesh copper grids and stained with lead citrate for further contrast. Imaging was performed using a Hitachi HT7700 electron microscope operating at 80 kV, with images captured via a charge-coupled device camera (Advanced Microscopy Techniques). Imaging was conducted at the MIMA2 platform (INRAE, Jouy-en-Josas, France). Thickness measurements were performed at the basal poles, excluding the apical pole. For the *Lp2X* mutant, which displays an irregular outer layer, thickness was measured between the peaks.

### Purification and structural analysis of PGN

PGN from *L. plantarum* strains was prepared as described previously^50^. PGN was digested with mutanolysin from *Streptomyces globisporus* (Sigma-Aldrich), and the resulting muropeptides were analyzed by RP-HPLC and MALDI-TOF mass spectrometry.

#### Drosophila melanogaster

Fly stocks were raised on standard food at 25°C and 70% relative humidity under a 12-hour light/12-hour dark cycle. For experiments involving PGN and bacterial exposure, the genotype used was a cross between Canton-S (Cs) and a control line (VDRC #60000TK). This controls the genetic background so that the anti-P1 primary antibody binds properly^51^. Expression in aversive gustatory sensory neurons expression was driven by *Gr66a-Gal4*^52^ (Bloomington #31284). For RNAi experiments, we used RNAi lines against *dredd* (Bloomington #34070), *basket* (Bloomington #35594), and *cactus* (Bloomington #37484), with (Bloomington #35784) as the RNAi control.

### Embryo sterilization

Embryo sterilization was performed as previously described^13^. Embryos were collected by filling the tube in which oviposition occurred with phosphate-buffered saline (PBS) and gently detaching them from the flies’ food with a small brush. A 40μm cell strainer was used to collect the embryos. The cell strainer containing the embryos was then dipped sequentially in 2.6% bleach for 3 min, 70% ethanol for 2 min, and sterile water for 2 min, before being transferred onto antibiotic-supplemented medium.

### Larval exposure protocol

Early third-instar larvae from sterilized embryos were placed for 30 min on MRS agar plates, either not inoculated (non-exposed group) or inoculated with *L. plantarum* strains. Bacterial lawns were prepared by spreading 200 µL of an overnight liquid MRS culture onto MRS agar plates, followed by overnight incubation at 37°C before larval exposure. Larvae were then transferred to plain agar plates for 2.5 h until dissection. For PGN exposure, larvae were placed on agar plates supplemented with 100 µg/mL PGN from the different *L. plantarum* strains; plain agar plates were used as controls.

### Dissections and immunohistochemistry

Third-instar larvae were collected and prepared for lymph gland dissection in cold PBS 1X. LGs were fixed in 4% paraformaldehyde (PFA) for 15 minutes, then washed twice for 5 minutes with 0.1% PBST (PBS with 0.1% Triton-X [ThermoFisher Scientific BP151100]). Blocking was performed with 16% normal goat serum (NGS) for 15 min. Samples were then incubated overnight at 4°C in a 1:100 dilution of anti-P1 (NimC P1 a+b) in 0.1% PBST primary antibody (gift from Dr. Istvan Ando, Hungarian Academy of Sciences, Hungary). After overnight incubation, the samples were washed twice for 5 minutes with 0.1% PBST and then blocked for 15 minutes with NGS. Secondary antibody incubation of the samples was performed for 2 hours at room temperature using a solution of donkey anti-mouse Alexa 488 (1:400 in 0.1% PBST), followed by 3 successive 5-minute washes with 0.1% PBST. LGs were mounted in glass-bottom mounting dishes using VECTASHIELD Antifade Mounting Medium with DAPI (H-1200, Vector Laboratories, RRID: AB2336790).

### Imaging

For lymph gland imaging, mounted LG were imaged after overnight incubation using a Leica SP8 inverted confocal microscope with a 40x oil immersion lens. Laser wavelengths were set at 405 nm and 488 nm for DAPI and Alexa staining, respectively. LG images were taken along the z-axis, 1.5 µm apart. Maximum projections were generated using an ImageJ script available at: (https://github.com/leosillon06-star/-Maximum-projections-ImageJ-script-.git).

### Statistical Analysis

Analysis of stained LG images was carried out using a custom-written MATLAB script^53^ (available through the Tanentzapf Lab’s GitHub account https://github.com/Tanentzapf-Lab), which was further optimized for this study. LGs were individually assessed to quantify P1-positive cells and total cell numbers based on nuclear staining. The ratio of P1-positive cells to total cell number was then calculated. Statistical tests were performed using GraphPad Prism 11 software. Sample sizes (n) are indicated in the figure legends. Biological replicates represent distinct larvae. Data for all quantitative experiments were collected on at least three different days.

## Acknowledgments

We thank the members of the GustaBrain lab for the comments on the manuscript. We thank Louis Romain for bacterial growth analysis. We are grateful to Marie-Pierre Chapot-Chartier for her helpful discussions and expert advice on peptidoglycan analysis. We thank the Bloomington and VDRC stock center for fly stocks. We thank Dr. Istvan Ando for the P1 antibodies. We thank the DImaCell Imaging Center facilities (INRAE, Université Bourgogne Europe) and Chrystel Deulvot for her expertise on confocal laser scanning microscopy.

## Funding

This work was supported by the grants from Conseil Régional de Bourgogne-Franche Comté (MULTISENS) to P.-Y.M; the CNRS (Atip-Avenir, CNRS Biology) to P.-Y.M, the Université Bourgogne Europe L.S.; and Qualiment BagoûtPro to P.-Y.M and E.H. MICALIS Institute funding to E.H., S.K., P.C., A.A., L.B.G.H.; GABI Institute funding to C.P.

## Author contributions

L.S.:Conceptualization, Formal analysis, Validation, Investigation, Visualization, Methodology, Writing – original draft; Writing (review and editing). P.-Y.M.: Conceptualization, Resources, Validation, Writing – original draft, Project administration, Writing (review and editing). E.H.: Conceptualization, Resources, Validation, Investigation, Visualization Writing (original draft), Project administration, Writing (review and editing) S.K.: Investigation, Visualization, Methodology. P.C.: Investigation, Visualization, Methodology. C.P.: Investigation, Visualization, Methodology. A.A.: Conceptualization, Resources. L.B.G.H.: Review and editing. L.B.: Resources.

## Competing interests

The authors declare no competing interests.

## Data and materials availability

All data are available upon request.

## Notes

### Competing Interest Statement

The authors have declared no competing interest.

