## Supplemental information for "Strain-specific detection of *Lactiplantibacillus plantarum* by peripheral gustatory receptor neurons stimulates plasmatocyte differentiation in *Drosophila* larvae"

**A**

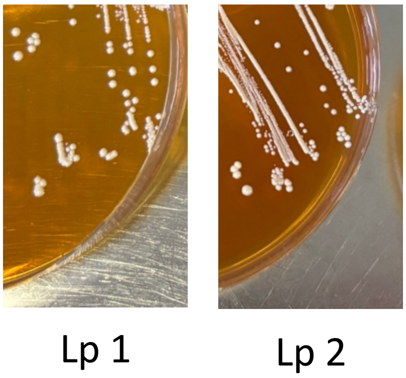


**B**

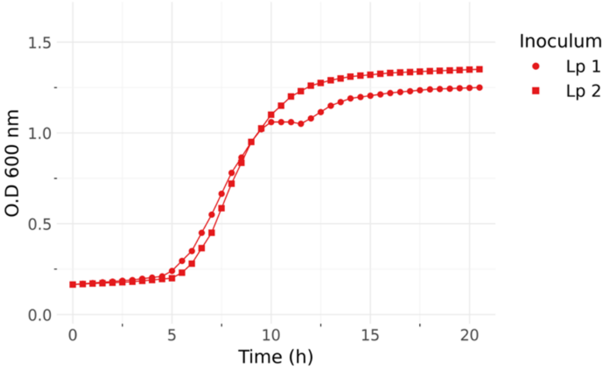


**Supplementary Figure 1. Growth kinetics of *L. plantarum* strains in MRS medium**

**(A)** *Lp1* and *Lp2* formed comparable colonies: small (1–2 mm), circular, convex, with entire margins and a smooth, glossy, creamy-white surface, consistent with the typical colony morphology of *L. plantarum*. **(B)** Growth kinetics of *Lp* strains in MRS medium monitored with a Tecan microplate reader at 37°C.

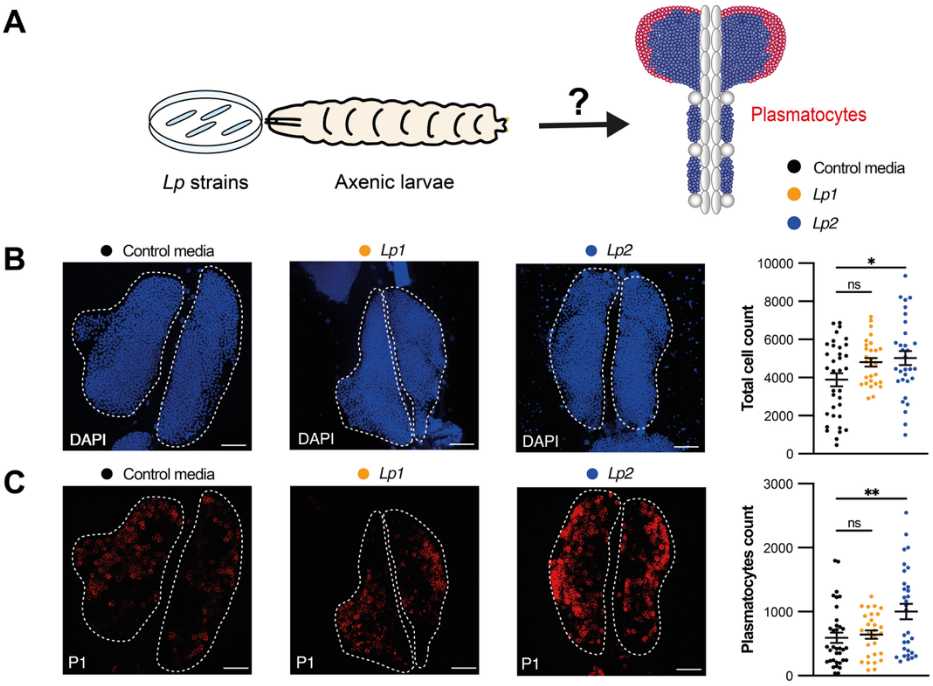


**Supplementary Figure 2. Tasting some *L. plantarum* strains promotes strain-specific plasmatocyte differentiation.** (**A**) Schematic representation of the protocol for the exposure of axenic larvae with some *Lp* strains. Axenic larvae are transferred to MRS plates containing either *Lp* strains (or without as a control) before LGs dissections. (**B**) Staining of lymph gland nuclei (DAPI, blue) in larvae exposed to control medium ($n = 35$), *Lp1* ($n = 28$) and *Lp2* ($n = 31$), and quantification of the total number of nuclei per lymph gland. (**C**) Staining of plasmatocytes (P1, red) in the same larvae exposed to control medium ($n = 35$), *Lp1* ($n = 28$) and *Lp2* ($n = 31$), and quantification of the ratio of P1-positive cells to total nuclei. Confocal microscope imaging scale bars are 50 µm. Values are shown as a scatterplot with main traits representing the mean ± SEM. Statistics: one-way ANOVA with Dunnett’s post hoc test, comparing each strain to control medium; $*p < 0.05$; $**p < 0.01$; ns: non significant.

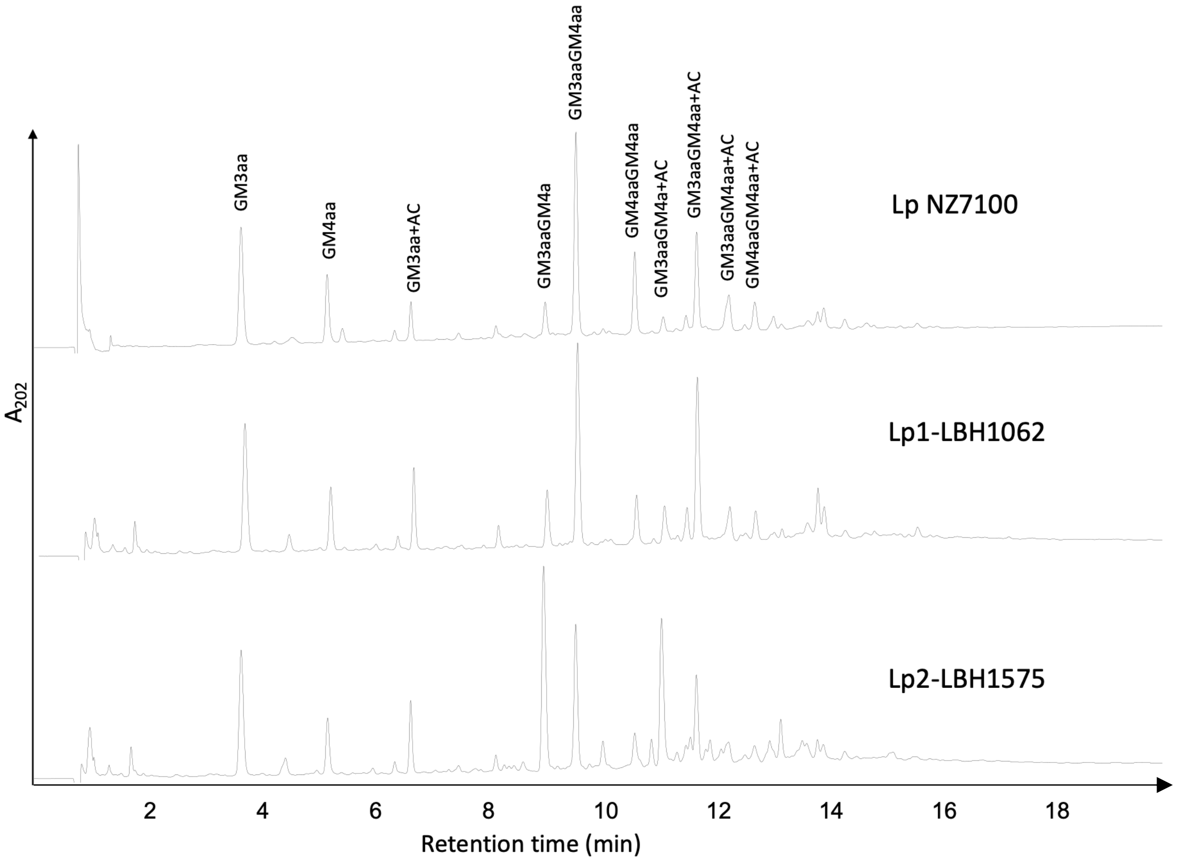


**Supplementary Figure 3. RP-HPLC separation of muropeptides from *Lp1* and *Lp2* compared with the reference strain NZ7100.** The muropeptide composition of *L. plantarum* NZ7100 peptidoglycan has been described previously[1] GM : N-Acetyl Glucosamine and N-Acetyl muramic acid, 3 : tri peptide (L-Ala-iGlu-mDAP), 4 : tetra peptide (L-Ala-iGlu-mDAP-D-Ala), a : isoγGlu Amidated ; aa : i-Glu amidated and m-DAP amidated

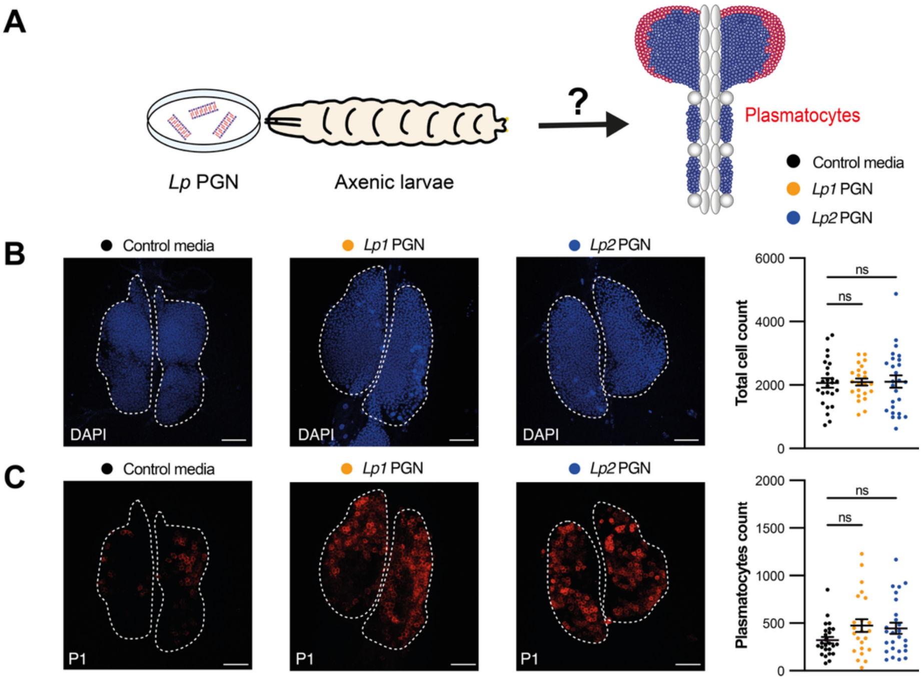


**Supplementary Figure 4. Tasting *L. plantarum* peptidoglycan promotes plasmatocyte differentiation.** (**A**) Schematic representation of the protocol for the exposure of axenic larvae with *Lp* PGN. Axenic larvae are transferred to agar plates containing either *Lp* PGN (100 µg/mL) or without (control) before LGs dissections. (**B**) Staining of LGs nuclei (DAPI, blue) in larvae exposed to control medium ($n = 25$), PGN from *Lp*1 ($n = 23$), or PGN from *Lp*2 ($n = 23$), and quantification of the total number of nuclei per lymph gland. (**C**) Staining of plasmatocytes (P1, red) in the same larvae exposed to control medium ($n = 25$), PGN from *Lp1* ($n = 23$), or PGN from *Lp2* ($n = 23$), and quantification of the ratio of P1-positive cells to total nuclei. Confocal microscope imaging scale bars are 50 µm. Values are shown as a scatterplot with main traits representing the mean ± SEM. Statistics: one-way ANOVA with Dunnett's post hoc test, comparing each condition to control medium; ns: non significant.

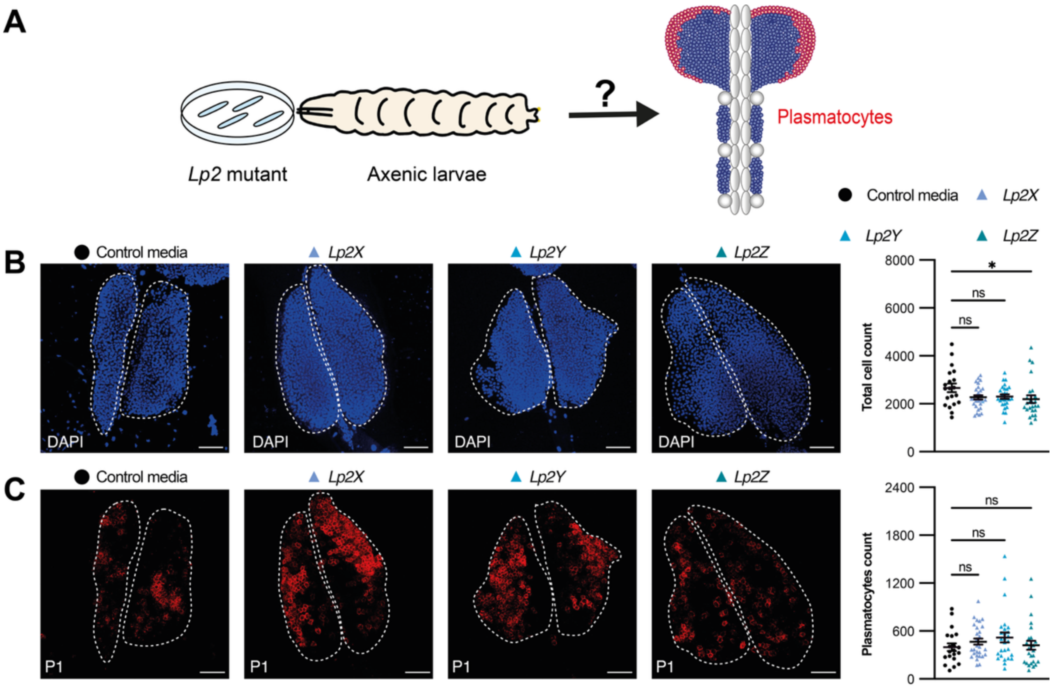


**Supplementary Figure 5. Cell wall thickness does not determine strain-specific plasmatocyte differentiation.** (**A**) Schematic representation of the protocol for the exposure of axenic larvae with *Lp2* mutants. Axenic larvae are transferred to agar plates containing either *Lp2* mutants (or without as a control) before LGs dissections. (**B**) Staining of lymph gland nuclei (DAPI, blue) in axenic larvae ($n = 20$) or larvae exposed to *Lp2X* ($n = 28$), *Lp2Y* ($n = 27$), or *Lp2Z* ($n = 25$), and quantification of the total number of nuclei per lymph gland. (**C**) Staining of plasmatocytes (P1, red) in the same larvae exposed to axenic larvae ($n = 20$) or larvae exposed to *Lp2X* ($n = 28$), *Lp2Y* ($n = 27$), or *Lp2Z* ($n = 25$), and quantification of the ratio of P1-positive cells to total nuclei. Confocal microscope imaging scale bars are 50 µm. Values are shown as a scatterplot with main traits representing the mean ± SEM. Statistics: one-way ANOVA with Dunnett's post hoc test, comparing each mutant to the axenic control; $*p < 0.05$, ns: non significant.

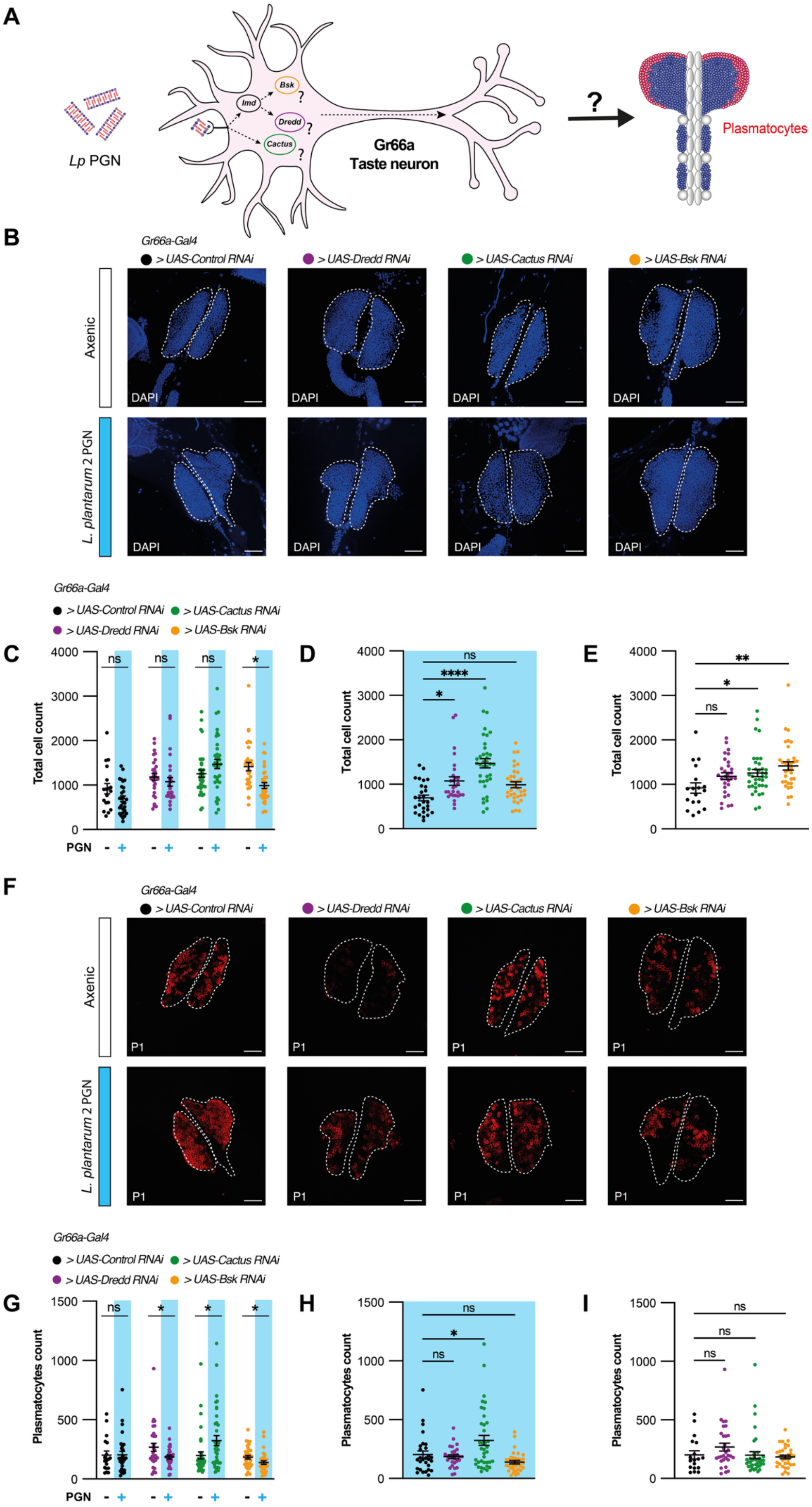

A
Lp PGN
Imd
Bsk
?
Dredd
?
Cactus
?
Gr66a
Taste neuron
?
Plasmatocytes
B
Gr66a-Gal4
> UAS-Control RNAi
> UAS-Dredd RNAi
> UAS-Cactus RNAi
> UAS-Bsk RNAi
Axenic
DAPI
DAPI
DAPI
DAPI
L. plantarum 2 PGN
DAPI
DAPI
DAPI
DAPI
Gr66a-Gal4
> UAS-Control RNAi
> UAS-Cactus RNAi
> UAS-Dredd RNAi
> UAS-Bsk RNAi
C
Total cell count
4000
3000
2000
1000
0
ns
ns
ns
*
PGN - + - + - + - +
D
Total cell count
4000
3000
2000
1000
0
ns
****
*
E
Total cell count
4000
3000
2000
1000
0
**
*
ns
F
Gr66a-Gal4
> UAS-Control RNAi
> UAS-Dredd RNAi
> UAS-Cactus RNAi
> UAS-Bsk RNAi
Axenic
P1
P1
P1
P1
L. plantarum 2 PGN
P1
P1
P1
P1
Gr66a-Gal4
> UAS-Control RNAi
> UAS-Cactus RNAi
> UAS-Dredd RNAi
> UAS-Bsk RNAi
G
Plasmatocytes count
1500
1000
500
0
ns
*
*
*
PGN - + - + - + - +
H
Plasmatocytes count
1500
1000
500
0
ns
*
ns
I
Plasmatocytes count
1500
1000
500
0
ns
ns
ns

**Supplementary Figure 6. A gustatory neuro-immune pathway links bacterial peptidoglycan sensing to plasmatocytes regulation.** (**A**) Schematic of the experimental protocol: axenic larvae expressing an empty RNAi control, *dredd* RNAi (Imd pathway), *cactus* RNAi (Toll pathway), or *basket* RNAi (JNK pathway) under the control of *Gr66a-GAL4* were exposed to either sterile medium or purified PGN from *Lp2*. (**B**) Staining of lymph gland nuclei (DAPI, blue) in larvae exposed to control medium (*Gr66a-GAL4>UAS-control RNAi*, $n = 18$; *dredd RNAi*, $n = 30$; *cactus RNAi*, $n = 37$; *basket RNAi*, $n = 33$) or PGN from *Lp2* (*control RNAi*, $n = 28$; *dredd RNAi*, $n = 28$; *cactus RNAi*, $n = 37$; *basket RNAi*, $n = 34$). (**C**) Quantification of the total number of nuclei per LG for each genotype, comparing control medium to PGN exposure. (**D**) Same quantification restricted to PGN-exposed larvae, comparing each RNAi genotype to the control RNAi. (**E**) Same quantification restricted to control-medium larvae, comparing each RNAi genotype to the control RNAi. (**F**) Staining of plasmatocytes (P1, red) in the same larvae exposed to control medium or PGN from *Lp2*, for each genotype (n as in B). Confocal microscope imaging scale bars are 50 µm. (**G**) Quantification of the ratio of P1-positive cells to total nuclei for each genotype, comparing control medium to PGN exposure, illustrating the effect of PGN within each genetic background. (**H**) Same quantification restricted to PGN-exposed larvae, comparing each RNAi genotype to the control RNAi, highlighting the requirement for Dredd and Basket in the PGN-induced response. (**I**) Same quantification restricted to control-medium larvae, comparing each RNAi genotype to the control RNAi, showing the contribution of Cactus and Basket to basal hemocyte differentiation. Values are shown as a scatterplot with main traits representing the mean ± SEM. Statistics: (C, G) two-tailed unpaired t-test comparing control medium versus PGN exposure within each genotype; (D, E, H, I) one-way ANOVA with Dunnett's post hoc test, comparing each RNAi genotype to the control RNAi within the same condition; *$p < 0.05$; **$p < 0.01$; ***$p < 0.001$; ns : non significant
